# Analysis of Epigenetic Clock Performance in Populations with Different Ethnicity

**DOI:** 10.64898/2026.12.07.771844

**Authors:** Alena Kalyakulina, Igor Yusipov, Vladimir Maximov, Andrew Ryabikov, Mikhail Ivanchenko, Sofia Malyutina

**Affiliations:** Research Institute of Internal and Preventive Medicine - Branch of Institute of Cytology and Genetics, Siberian Branch of the Russian Academy of Sciences, Novosibirsk, Russia, 630090; Institute of Biogerontology, Lobachevsky State University, Nizhny Novgorod, Russia, 603022

**Keywords:** DNA methylation, Epigenetic clocks, Cross-ethnic differences, Epigenetic clock performance, Caucasian population, Yakutian population

## Abstract

DNA methylation-based aging measures are increasingly used to assess biological aging, but their performance may vary across datasets and populations, potentially affecting between-group comparisons. We evaluated 61 DNA methylation-based aging measures using whole-blood data from 545 participants belonging to Caucasian and Yakutian groups from 3 regions of Russia. We assessed the availability of required CpG sites and sensitivity to CpG-site filtering. For age-estimating clocks, we also evaluated chronological age prediction using correlation, prediction error, and systematic bias. Eighteen measures showed moderate or significant differences between unfiltered and filtered data, indicating variable technical robustness. Age prediction performance varied across clocks, with some showing substantial systematic bias despite strong correlations with chronological age. Between-group comparisons revealed heterogeneous patterns rather than a uniform trend of accelerated or decelerated aging. Among age-estimating clocks, Han and RetroelementAgeV2 showed pronounced group differences and relative robustness to filtering. SystemsAge revealed differences across physiological systems, particularly the musculoskeletal and immune systems. Among measures not expressed in years, HypoClock showed the strongest between-group difference and was relatively robust to filtering. Correlation patterns also differed between groups, whereas dimensionality reduction showed no clear group separation. The results illustrate that performance and applicability should be evaluated before using epigenetic measures for cross-population comparisons. Model selection should account for both biological relevance and sensitivity to data processing.

## Introduction

Aging is a heterogeneous and multidimensional process, the rate and consequences of which vary substantially among individuals of the same chronological age. Consequently, the number of years lived is a necessary but insufficient measure of the aging process. Chronological age alone cannot fully capture individual differences in physiological status, functional reserve, or the risk of age-related diseases [1–3]. To characterize these differences, the concept of biological age has been proposed. Biological age is based on a set of measurable characteristics that reflect the accumulation of age-related changes across multiple levels of biological organization. The difference between biological and chronological age is commonly interpreted as an indicator of accelerated or decelerated biological aging [3,4]. Biological age can be assessed using physiological and clinical parameters; however, advances in high-throughput molecular technologies have enabled the use of molecular biomarkers to provide a more comprehensive characterization of the aging process [1,3,5]. Among these molecular approaches, epigenetic clocks have emerged as prominent tools that use combinations of age-associated DNA methylation patterns to estimate epigenetic age and quantify its deviation from chronological age [4,6–9]. Accumulating evidence indicates that age-related changes in DNA methylation, a key epigenetic process, are widespread across human tissues and are associated with multiple aspects of aging and health. These findings highlight the potential of epigenetic markers as valuable tools for investigating interindividual differences in biological aging [10,11].

The development of epigenetic clocks has led to a transition from models primarily designed to estimate chronological age to tools targeting diverse aspects of biological aging. The first widely used models, such as the Horvath and Hannum clocks, were trained to predict chronological age and provided quantitative estimates of age based on DNA methylation profiles [6,7]. Subsequent models shifted the focus toward clinically relevant phenotypes and the risk of adverse health outcomes. DNAm PhenoAge was developed to estimate phenotypic age based on a composite of clinical biomarkers and chronological age, whereas DNAm GrimAge incorporated epigenetic surrogates of multiple biomarkers and risk factors to improve the prediction of mortality and morbidity [4,9]. The scope was subsequently extended from estimating biological age to assessing the pace of aging, with DunedinPACE representing a prominent example of an epigenetic measure designed to quantify an individual’s rate of physiological decline [12]. More recent approaches have incorporated causal information into the selection of CpG sites. For example, Ying et al. used epigenome-wide Mendelian randomization to identify CpG sites with putative causal relationships to aging-related traits and developed causality-enriched clocks, including DamAge and AdaptAge [13]. This diversity reflects the different biological questions for which individual models were developed [14], but it also creates an important challenge for their transferability across studies. High predictive accuracy in the original development cohort does not guarantee comparable performance in an independent dataset [15]. The practical applicability of a clock may depend on the type and coverage of the methylation platform, the availability of clock CpGs after quality control, and other aspects of data preprocessing. For example, a direct comparison of the Illumina 450K and EPIC platforms showed that, despite high agreement in epigenetic age estimates, differences between platforms and preprocessing methods could result in systematic differences in age estimates and prediction error [16]. Moreover, studies aimed at harmonizing Illumina 450K and EPIC data have demonstrated that normalization and probe filtering can substantially affect cross-platform comparability [17]. Therefore, when epigenetic clocks are used for biological comparisons across populations, their applicability should first be characterized in the specific dataset under investigation. Such an evaluation should consider not only the accuracy reported in the original literature, but also the extent to which the required features are available and retained in the target dataset and whether the resulting estimates show adequate reliability for subsequent analyses.

The applicability of an epigenetic clock across datasets depends not only on the properties of the model itself, but also on the completeness and consistency with which its input features are represented in the target dataset. For each model, three relevant sets of CpG sites can be distinguished: sites included in the final model, sites represented on the methylation platform used, and sites retained after quality control and preprocessing. These sets do not necessarily overlap completely, meaning that the same model may be applied to different datasets using different subsets of its original input features. Such differences may affect the accuracy, bias, and comparability of the resulting estimates. This issue is particularly important in cross-population studies, where differences in the availability of individual clock CpGs or in the quality of their measurements between groups may lead to technical variation being misinterpreted as a biological difference in epigenetic aging. Experimental and methodological studies have demonstrated that epigenetic clock estimates can be sensitive to preprocessing procedures and the quality of the underlying methylation data [16,18]. Furthermore, the generalizability of epigenetic predictors across populations cannot be assumed. Although evidence in this area remains limited and heterogeneous, differences in prediction accuracy, error magnitude, and epigenetic age acceleration have been reported across populations with different ancestral and/or ethnic backgrounds [19,20]. In addition, a large-scale analysis incorporating data from multiple countries and populations demonstrated substantial heterogeneity in the performance of widely used epigenetic clocks across populations [21]. Therefore, when comparing populations, it is essential to characterize CpG coverage, the effects of quality control and preprocessing, and the applicability of individual models in the target dataset. Such an assessment is necessary for distinguishing biologically meaningful differences in epigenetic aging from differences that may arise from unequal model applicability across datasets.

Variation in epigenetic aging is shaped by numerous interacting factors and should therefore be viewed as the result of a complex interplay between biological, behavioral, and environmental influences. Smoking, diet, physical activity, socioeconomic conditions, chronic diseases, and environmental exposures have all been associated with age-related variation in DNA methylation and epigenetic aging measures [10,22,23]. At the same time, genetic and population background, early-life development, and prenatal exposures may contribute to the establishment of the epigenetic landscape and influence its subsequent trajectory [10,24]. Consequently, differences in epigenetic aging may arise even among populations living within the same country, particularly when they differ in ancestry, living conditions, or cumulative environmental exposures. This possibility is supported by studies reporting differences in DNA methylation profiles and epigenetic aging measures across populations, although the direction and magnitude of these differences may depend on the specific epigenetic clock or aging metric considered. For example, studies comparing African American and White participants have identified differences in age-associated DNA methylation patterns and measures of epigenetic age acceleration [25], while analyses of Indigenous populations, including the Tsimane population, have demonstrated population-specific differences in the performance of individual epigenetic clocks and highlighted the importance of evaluating these biomarkers in populations that have been underrepresented in their development [26]. A large-scale analysis of individuals from 25 countries and 31 ethnic groups further demonstrated substantial heterogeneity in epigenetic age acceleration, with different clocks often producing non-concordant patterns across populations [21]. Thus, studying epigenetic aging in regional and population-specific contexts can provide insight into the biological heterogeneity of aging while also helping to determine the extent to which existing epigenetic biomarkers are generalizable across populations. This is particularly important when applying these models to populations that were not represented in their original development and when interpreting population-associated differences in epigenetic aging.

In this study, we combined an assessment of the applicability of epigenetic clocks with an analysis of population variability in DNA methylation-based aging measures. First, several dozen models, including clocks estimating chronological or biological age, as well as aging-related metrics not expressed in years, were systematically characterized with respect to the availability of their required CpG sites and their retention after quality control and preprocessing. For age-estimating clocks, we additionally evaluated their ability to reproduce chronological age using prediction error, correlation with chronological age, and systematic bias. We also examined the effect of CpG filtering on the resulting aging measures. The evaluated models were then considered in the cross-population analysis. We investigated differences in epigenetic aging between the Central Russian and Siberian populations, considered jointly as the Caucasian group, and the Yakut population, all residing within the Russian Federation, while accounting for age, sex, and other available demographic and socioeconomic characteristics. To characterize these differences, we applied complementary analytical approaches, including ANCOVA, Random Forest classification, mutual information analysis, correlation network analysis, differential edge network analysis, and dimensionality reduction. This study design allowed us to characterize the applicability of existing epigenetic aging models to the study data and to determine whether population-associated differences are observed not only in individual aging measures but also in their joint multivariate structure.

## Results

### Study cohort and phenotypic characteristics

The study comprised two groups with distinct ethnic and geographic backgrounds. The Caucasian group consisted of individuals of European ancestry residing in Central Russia and Siberia, predominantly in the Nizhny Novgorod and Novosibirsk regions, respectively. Despite their geographic separation, Central Russia and Siberia are characterized by continental climates with pronounced seasonal variation. In contrast, the Yakutian group consisted of Indigenous Yakut (Sakha) individuals, an Indigenous East Siberian population (East Asian ancestry), residing in the Republic of Sakha (Yakutia), which is characterized by a substantially more severe continental climate, with prolonged periods of extreme cold and a much greater seasonal temperature range [27].

The study included 545 participants representing the two ethnic groups. The Caucasian group comprised 444 participants from Central Russia (Nizhny Novgorod region, n = 82) and Siberia (Novosibirsk region, n = 362), whereas the Yakutian group (Yakutia) comprised 101 participants, showing substantial imbalance between groups. The age distribution of the participants was heterogeneous (Figure 1A). In the Caucasian group, participants were predominantly concentrated between 45 and 70 years of age, whereas fewer participants were represented outside this range. The Yakutian group covered a broader age range. Thus, the study sample showed substantial age heterogeneity, which was particularly pronounced in the Caucasian group.

**Figure 1.**
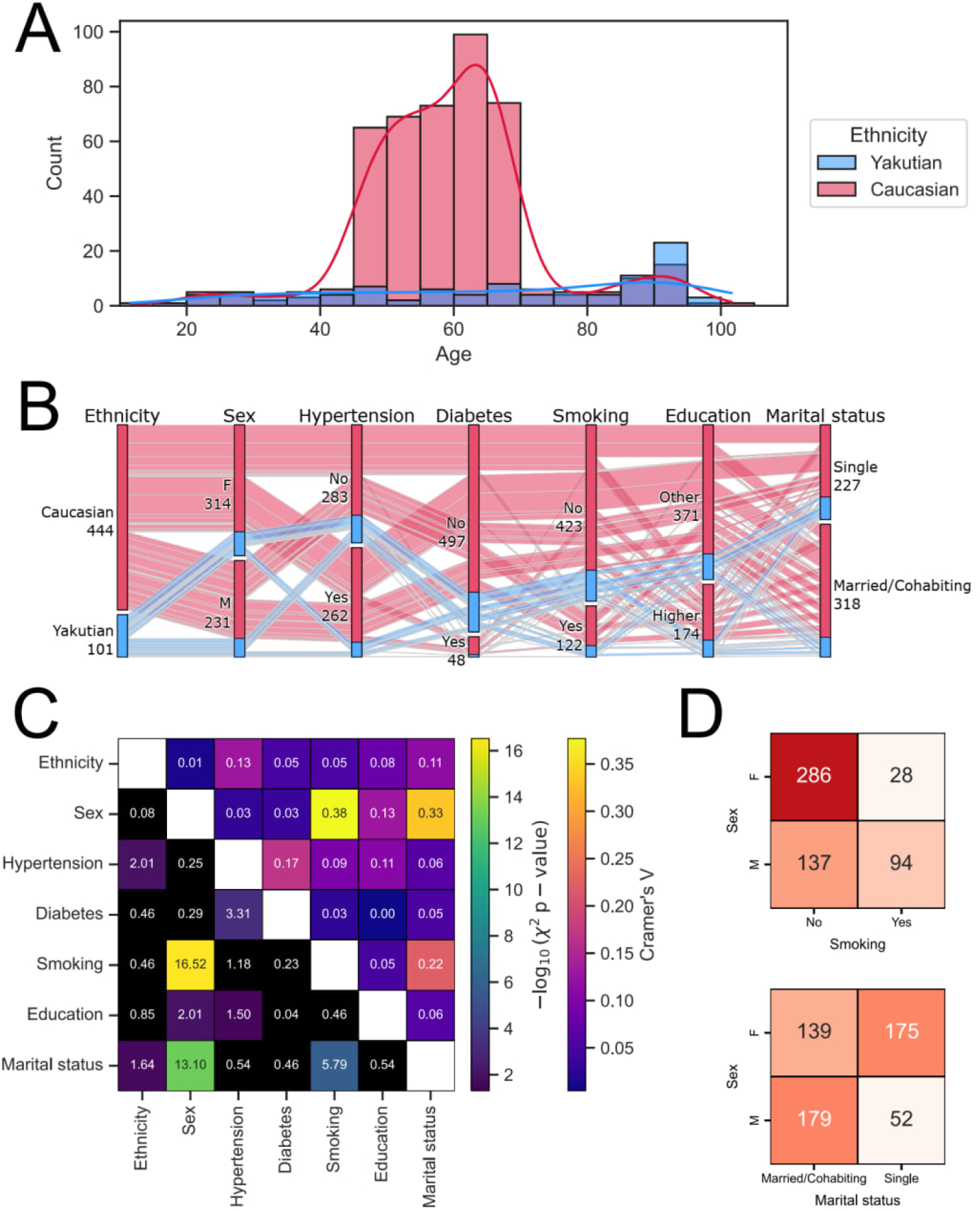
Characteristics of the study cohort and associations among phenotypic features. (A) Distribution of participants by chronological age. Red bars show the age distribution in the Caucasian group, and blue bars show the age distribution in the Yakutian group. Lines of the corresponding colors indicate the respective density distributions. (B) Distribution of key phenotypic characteristics among participants. The streams represent the corresponding feature categories, with their widths proportional to the number of participants. The Caucasian and Yakutian groups are denoted by red and blue, respectively. (C) Pairwise associations between categorical phenotypic features. The lower triangle of the matrix shows the statistical significance of the associations as -log10 of the FDR-adjusted p-value from the chi-square test, whereas the upper triangle shows the effect size estimated using Cramer’s V. The color scales represent the values of the corresponding metrics. Black indicates associations that did not reach statistical significance after FDR correction. (D) Distribution of participants across the two most pronounced associations. The upper panel shows the distribution of smoking status (No, Yes) by sex (Female, Male), whereas the lower panel shows the distribution of marital status (Single, Married/Cohabiting) by sex. The number of participants in each category is indicated within the corresponding segment.

In addition to DNA methylation and chronological age data, supplementary phenotypic and socioeconomic information was available for the participants, including sex, hypertension and diabetes mellitus type 2 (T2DM) status, smoking status, educational level, and marital status (Figure 1B). In the total sample, 314 participants were women (57.6%) and 231 were men (42.4%). Hypertension was recorded in 262 participants (48.1%), diabetes in 48 participants (8.8%), and 122 participants (22.4%) were classified as smokers. A total of 174 participants (31.9%) had higher education, whereas 371 (68.1%) had lower levels of education. Marital status was reported as Single for 227 participants (41.7%) and as Married/Cohabiting for 318 participants (58.3%). As shown in Figure 1B, no substantial imbalance was observed between the ethnicities with respect to the phenotypic characteristics presented.

These variables were selected as potential covariates because factors such as sex, smoking, chronic diseases, socioeconomic characteristics, and marital status may be associated with both DNA methylation profiles and epigenetic aging measures. Sex is associated with a wide range of differences in DNA methylation, including persistent sex-specific differences at individual CpG sites and in co-methylated regions; moreover, age-related changes in DNA methylation may differ between men and women [28,29]. Smoking is one of the major environmental factors associated with changes in DNA methylation, and a large-scale meta-analysis identified numerous CpG sites associated with smoking [30]. Subsequent studies have demonstrated associations between smoking-related epigenetic changes and accelerated epigenetic aging [31,32]. Blood pressure and diabetes have also been associated with changes in DNA methylation and measures of epigenetic aging [33,34]. Educational attainment and other indicators of socioeconomic status have likewise been associated with variation in DNA methylation [35,36], while lower educational attainment has been associated with accelerated epigenetic aging across a range of epigenetic clocks, although the direction and magnitude of these associations depend on the specific measure considered [37]. Finally, associations between marital status and measures of epigenetic aging have been reported, with the nature of these associations potentially differing between men and women [38]. Thus, the phenotypic characteristics described above may contribute to variability in DNA methylation-based aging measures and represent potential sources of systematic variation among participants. Accordingly, the relevant variables were included as covariates in subsequent statistical models, where applicable, to reduce their potential influence when assessing associations between ethnic groups and epigenetic aging measures.

The phenotypic variables in the study cohort were not statistically independent of one another (Figure 1C). To assess associations between the categorical variables, we performed chi-square tests of independence, followed by false discovery rate (FDR) correction of the p-values. The strength of each association was quantified using Cramer’s V. Thus, the FDR-adjusted p-value reflected the statistical evidence for an association, whereas Cramer’s V indicated its effect size. The strongest associations were observed for the Sex-Smoking and Sex-Marital Status pairs (Figure 1C). Cramer’s V was 0.38 for Sex-Smoking and 0.33 for Sex-Marital Status, representing the largest effect sizes among the categorical variable pairs examined.

The association between sex and smoking was characterized by a substantially higher prevalence of smoking among men. As shown in Figure 1D, 94 of 231 men (40.7%) and 28 of 314 women (8.9%) were smokers. This pattern is consistent with the general trend reported for the Russian population, where smoking prevalence has historically been substantially higher among men, although the gap between men and women has narrowed over time [39].

A pronounced association was also observed between sex and marital status. The Single category included 175 of 314 women (55.7%) and 52 of 231 men (22.5%), whereas the Married/Cohabiting category included 139 women (44.3%) and 179 men (77.5%) (Figure 1D). This difference may be related, at least in part, to the age structure of the study sample and the substantial sex gap in life expectancy in Russia. The Russian population has historically been characterized by a pronounced difference in life expectancy between men and women [40]. Studies of marital patterns in older age groups suggest that higher male mortality and age differences between partners may influence the likelihood of women being married in later life [41]. However, the Single category cannot be interpreted unambiguously as indicating the absence of a partner due to widowhood, as it may also include participants who have never married, as well as those who are divorced or separated. Therefore, the observed association between sex and marital status may reflect the combined influence of the age structure of the sample, sex differences in mortality, and patterns of marital behavior. Phenotypic characteristics of all participants can be found in Supplementary Table.

### Performance of DNA methylation-based aging measures and their sensitivity to probe filtering

To investigate differences between ethnic groups, we evaluated a broad set of DNA methylation-based aging measures. These included epigenetic clocks that estimate biological age in years, as well as epigenetic aging metrics expressed in other units. Before calculating the outputs of these models, however, the DNA methylation data must undergo preprocessing, including quality control (QC), normalization, and probe filtering. The choice of preprocessing procedures can affect the resulting data and, consequently, downstream analyses. In particular, studies investigating the harmonization of Illumina 450K and EPIC array data have shown that preprocessing and filtering procedures can influence data comparability across platforms [17]. Therefore, when applying published epigenetic models to a new cohort, it is important to assess the availability of the required CpG sites after preprocessing and filtering.

One limitation in applying epigenetic clocks is that some CpG sites required by a model may be absent from the methylation array platform used or may be removed during QC or additional filtering. Such exclusions may be motivated by technical concerns regarding probe reliability, including potential cross-reactivity and genetic variants within the probe sequence. However, CpG sites flagged as potentially unreliable may still be included among the features used in published models. Consequently, filtering can reduce the overlap between the CpG sites required by a model and those retained in the dataset, potentially limiting the availability of the original input features needed to calculate the model’s output.

When required input features are unavailable, imputation may be used, depending on the model implementation. Common approaches include replacing missing values with means or medians derived from a reference dataset, as well as methods based on k-nearest neighbors (KNN). However, the reference datasets used in original models for imputation may differ from the study cohort in terms of age, sex distribution, population background, and health status. Consequently, some input values used to calculate aging measures may be imputed rather than derived from direct methylation measurements in the study participants. Nevertheless, imputation does not necessarily introduce systematic bias; its effects depend on the imputation method, the characteristics of the reference data, and the structure of the missing data. For models requiring CpG sites that were either absent from the EPICv1 platform or excluded during filtering, the handling of missing input features depended on the implementation of each model in the pyaging library [42].

A key methodological trade-off is whether to retain the original methylation signals measured directly in the study cohort, even if some may be potentially unreliable, or to exclude potentially problematic probes and rely on imputation to recover the missing features. To investigate the implications of these two strategies, we compared two versions of the calculations, Unfiltered and Filtered. The Unfiltered version retained the original probe signals from the study dataset without additional probe exclusion, including signals from probes that did not fully meet the QC criteria in SeSAMe [43] and probes identified in published lists of potentially unreliable probes [44]. Thus, Unfiltered represents an approach that prioritizes retaining cohort-specific measurements, regardless of their potential reliability. In contrast, the Filtered version excluded probes that, first, failed the specified QC criteria, as well as, second, those identified as cross-reactive or carrying genetic variants at the target CpG site, the single-base extension (SBE) position, or within the probe body [44]. The second group comprised substantially more probes than those failing QC (66532 paper-reported CpGs vs 318 QC-unreliable CpGs, see Methods for details). Consequently, features removed during filtering were handled through the imputation procedure implemented in pyaging rather than being represented by their original measured signals. Although this strategy reduces reliance on potentially unreliable measurements, imputation may introduce dependencies on the reference data or patterns learned by the imputation algorithm, potentially contributing signals that do not originate directly from the study cohort.

Following these steps, both datasets were processed using the pyaging library to calculate epigenetic clocks and other epigenetic aging metrics. Thus, comparing the Unfiltered and Filtered versions allowed us to assess the sensitivity of the resulting aging measures to probe filtering and the associated changes in input feature availability and handling of missing features. This comparison also provided an indirect assessment of how the handling of missing input features works in the context of DNA methylation-based aging models.

When interpreting the results, we considered that epigenetic clocks and other DNA methylation-based aging measures were developed using different generations of Illumina methylation array platforms, including 27K, 450K, EPICv1, EPICv2, and MSA. Because all samples in this study were profiled using EPICv1, we focused on the availability of the required input CpG sites on this platform. Figure 2 shows the proportion of CpG sites required by each model that are represented on EPICv1 (column “% CpGs in EPIC”) and the proportion retained after probe filtering (column “% CpGs Passed”). For most models, EPICv1 coverage was close to 100%. However, some models, including YingCausAge, ZhangMortality, and epiTOC2, showed lower coverage. Thus, for these models, some required input features were unavailable directly from the EPICv1 data even before filtering. The difference between “% CpGs in EPIC” and “% CpGs Passed” reflects the additional loss of available CpG sites resulting from probe filtering. By definition, the proportion of CpG sites retained after filtering cannot exceed the proportion represented on the platform.

**Figure 2.**
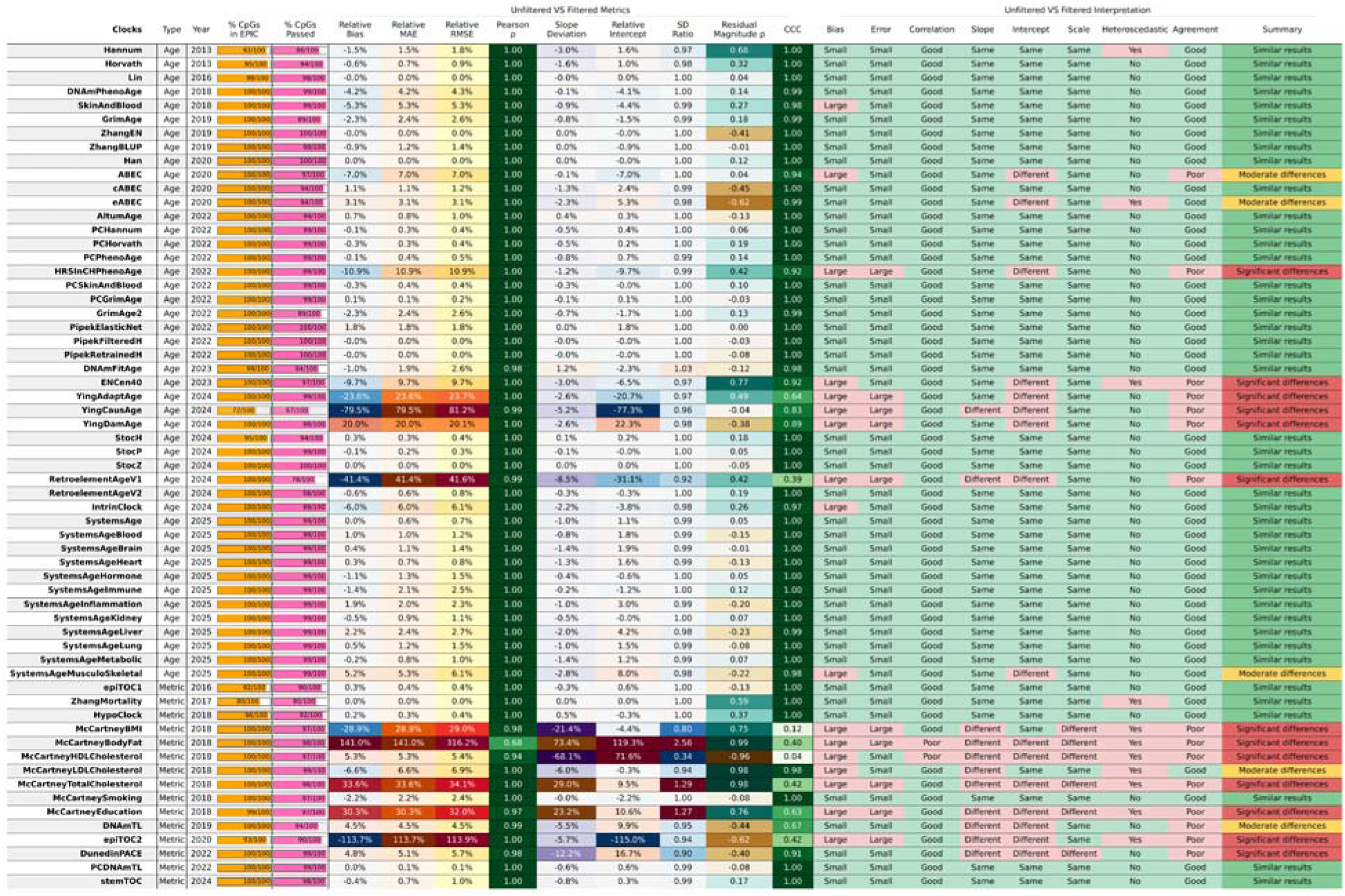
Applicability of epigenetic clocks and other DNA methylation-based aging metrics to Illumina EPICv1 data and their sensitivity to probe filtering. Summary of the evaluated measures, including their type, year of publication, the proportion of required CpG sites represented on the EPICv1 platform (% CpGs in EPIC), and the proportion retained after probe filtering (% CpGs Passed). Agreement between the Unfiltered and Filtered versions was assessed using Relative Bias, Relative MAE, Relative RMSE, Pearson’s correlation coefficient, Slope Deviation, Relative Intercept, SD Ratio, Residual Magnitude rho, and Lin’s concordance correlation coefficient (CCC). Additional columns provide categorical interpretations of these metrics and an overall classification of the differences between versions.

To assess the agreement between the Unfiltered and Filtered versions, we used a set of complementary metrics (Figure 2). This approach was necessary because differences between the two versions can manifest in several ways, including systematic bias, changes in scale, increased errors for individual observations, or changes in the relative positioning of participants. Correlation alone is insufficient to assess agreement: even when two sets of measurements are highly correlated, substantial systematic differences may remain [45]. Therefore, in addition to correlation, we evaluated bias, relative errors, regression parameters, differences in variance, and Lin’s concordance correlation coefficient (CCC).

Relative bias was used to characterize systematic differences between the Unfiltered and Filtered versions, with values exceeding 5% considered indicative of potentially meaningful bias. Relative mean absolute error (MAE) quantified the average magnitude of discrepancies, whereas relative root mean square error (RMSE) placed greater weight on larger errors. Errors were considered small when relative MAE was below 10% and relative RMSE was below 20%. Pearson’s correlation coefficient was used to assess whether the relative ordering of participants was preserved, with values above 0.95 indicating strong correlation. Slope deviation and relative intercept were used to assess differences in the slope and intercept of the linear relationship, respectively; absolute values exceeding 5% were considered indicative of potentially meaningful deviations. The SD ratio was used to assess differences in the variance, with deviations from 1 exceeding 0.1 considered potentially meaningful. Residual magnitude rho quantified the association between the absolute difference between versions and the magnitude of the measurements, thereby helping to identify potential heteroscedasticity. Absolute values exceeding 0.5 were interpreted as indicating a strong association. Finally, CCC was used to assess overall agreement between the two versions by accounting for both correlation and deviations from the line of perfect agreement [46]. According to the criteria adopted in this study, CCC values below 0.95 indicated insufficient agreement. Detailed metric definitions and interpretation criteria are provided in the Methods section.

Using multiple metrics allowed us to characterize the sensitivity of aging measures to probe filtering from different perspectives. For example, high correlation could coexist with substantial systematic bias or differences in scale. Similarly, a small average error did not necessarily rule out substantial discrepancies for individual participants or within specific ranges of measurement values. The final classification was based on the number of interpretation characteristics indicating potential problems. Eight characteristics were considered: Bias, Error, Correlation, Slope, Intercept, Scale, Heteroscedasticity, and Agreement. All characteristics were treated equally. Measures with zero or one problematic characteristic were classified as showing similar results; those with two or three problematic characteristics were classified as showing moderate differences; and those with more than three were classified as showing significant differences. All thresholds were used as study-specific interpretation criteria rather than universal cutoffs.

The comparison identified 13 measures with significant differences between the Unfiltered and Filtered versions and five additional measures with moderate differences (Figure 2). For the remaining 43 measures, the results obtained using the two versions were classified as similar. Overall, 18 of the 61 measures showed moderate or significant differences between versions. The nature of the discrepancies varied across measures, including systematic bias, differences in error magnitude, changes in the slope or intercept of the relationship between versions, differences in scale, heteroscedasticity, and insufficient agreement. These findings indicate that sensitivity to probe filtering cannot be fully characterized solely by the proportion of retained CpG sites or by a single error metric. Instead, a comprehensive assessment of multiple characteristics is needed to evaluate the robustness of model outputs to changes in input feature availability and the handling of missing features. Accordingly, the classification reflects not only sensitivity to probe filtering itself but also the extent to which the resulting model outputs depend on the handling of missing input features, including imputation procedures implemented in the models.

Figure 3 illustrates the measures classified as showing moderate or significant differences between the Unfiltered and Filtered versions using two complementary panels for each measure. The first panel shows the distributions of the calculated values in relation to chronological age, allowing visual assessment of differences in their age-related patterns. The second panel (Bland-Altman plot) shows the difference between the two versions against their mean, allowing assessment of systematic bias, the magnitude and variability of individual discrepancies, and potential heteroscedasticity. Points outside the horizontal limits of agreement indicate discrepancies exceeding the expected range. A positive slope suggests that the difference between versions tends to increase with the magnitude of the measurements, whereas a negative slope indicates that the difference tends to decrease. A systematic offset from zero indicates bias between the versions. These panels, when combined with the metrics from Figure 2, provide complementary views of how probe filtering affects the age-related patterns and agreement of the resulting measures.

**Figure 3.**
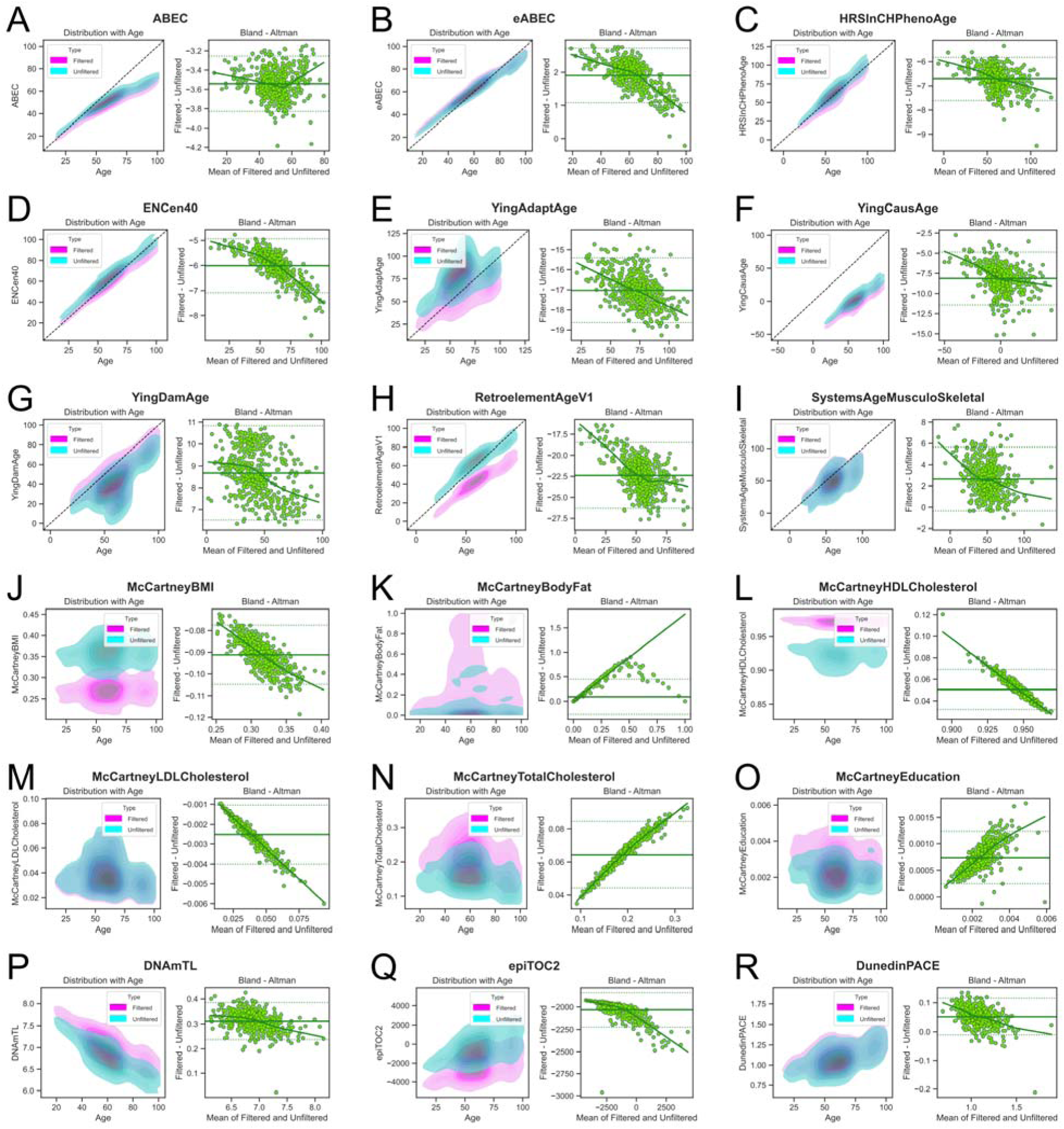
Graphical comparison of the 18 measures classified as showing moderate and significant differences between the Unfiltered and Filtered versions. For each measure, the left panel shows the distribution of values by chronological age; the right panel shows a Bland-Altman plot of the difference between versions against their mean. Cyan and magenta represent the Unfiltered and Filtered versions, respectively.

The observed discrepancies differed substantially across measures. For YingCausAge, only 72% of the required CpG sites were represented on EPICv1, and this proportion decreased to 67% after probe filtering. The model showed a large negative relative bias (-79.5%), high relative errors (MAE, 79.5%; RMSE, 81.2%), and insufficient agreement between versions (CCC, 0.83). These findings indicate that the outputs of YingCausAge were highly sensitive to the differences in input features between the two data versions. However, incomplete coverage alone does not explain all observed discrepancies: YingAdaptAge and YingDamAge also showed substantial differences despite having 100% of their required CpG sites represented on EPICv1 before filtering. Their relative biases were -23.6% and 20.0%, respectively, with CCC values of 0.64 and 0.89. This pattern suggests that sensitivity may depend not only on the proportion of unavailable CpG sites but also on the identity and contribution of the affected features and on how missing input features are handled.

RetroelementAgeV1 provides a complementary example. Although all required CpG sites were represented on EPICv1 before filtering, only 78% remained available afterward. The two versions showed a large negative relative bias (-41.4%) and poor overall agreement (CCC, 0.39). Thus, high initial coverage of the required features does not necessarily ensure that a model’s outputs will be robust to probe filtering. The identity of the excluded sites and their contribution to the model output may be important, although the present comparison does not establish the specific mechanism responsible for the observed discrepancies.

Other measures illustrate how high correlation can coexist with poor agreement. For McCartneyHDLCholesterol, the Pearson correlation between versions was 0.94, whereas the CCC was only 0.04. The relationship between the versions also showed a substantial slope deviation (-68.1%), a large relative intercept (71.6%), and a marked difference in variance (SD ratio, 0.34). This indicates that correlation alone did not capture the magnitude of the differences between the resulting values. For McCartneyBodyFat, discrepancies were particularly pronounced, with relative MAE and RMSE of 141.0% and 316.2%, respectively, an SD ratio of 2.56, and a CCC of 0.40. These results indicate substantial differences in both error magnitude and variance. Similarly, epiTOC2 showed a large negative relative bias (-113.7%), high relative errors, and poor agreement (CCC, 0.42); the Filtered version also produced negative values. These examples demonstrate that probe filtering can affect not only age estimates expressed in years but also other DNA methylation-based aging metrics.

Importantly, the degree of agreement could not be inferred from correlation or average error alone. For example, DunedinPACE showed a high Pearson correlation (0.98) and relatively small relative errors (MAE, 5.1%; RMSE, 5.7%), but its slope deviation (-12.2%) and relative intercept (16.7%) indicated systematic differences between versions, and its CCC was 0.91. DNAmTL, classified as showing moderate differences, likewise showed a high correlation (0.99) but a lower CCC (0.67). These cases illustrate why multiple complementary metrics and visualizations are needed to characterize the sensitivity of individual measures to the nature of input features.

Overall, the comparison indicates that the outputs of some DNA methylation-based aging measures depend substantially on which CpG sites remain available after filtering and on how unavailable input features are handled. The observed differences may reflect changes in the effective input to the models, including the handling or imputation of missing features. Measures classified as showing moderate or significant differences should therefore be interpreted cautiously in subsequent analyses, particularly when comparing ethnic groups, because apparent between-group differences may be sensitive to the preprocessing and missing-feature handling choices used to calculate the measures.

All evaluated measures were retained for the subsequent ethnicity-specific analyses, but their results will be interpreted in light of their sensitivity to probe filtering and the associated handling of missing input features. Particular caution is warranted for measures classified as showing significant differences between the Unfiltered and Filtered versions. For these measures, the observed discrepancies indicate that the availability and handling of specific CpG sites can substantially influence the resulting values. CpG sites excluded during QC and additional filtering may therefore represent important inputs for the corresponding models. When these features are unavailable, the resulting values may depend on imputation implemented in the original models, which were developed using reference datasets that may differ from the present cohort in population background and other characteristics. Consequently, differences between ethnic groups estimated using filtering-sensitive measures may partly reflect differences in input feature availability and its handling rather than biological differences alone. This possibility should be considered when interpreting the results, particularly for measures classified as showing significant differences between versions. Measures classified as showing moderate differences will also be interpreted cautiously, while measures showing similar results across versions provide greater evidence of robustness to the probe-filtering procedures evaluated here. Calculated methylation-based aging measures for all participants can be found in Supplementary Table.

### Ethnic differences in epigenetic age acceleration

Before comparing the ethnic groups, we assessed the relationship between epigenetic clock estimates and chronological age to select an appropriate approach for calculating epigenetic age acceleration. Two commonly used approaches are the difference between estimated epigenetic age and chronological age; the residuals from a linear regression of estimated epigenetic age on chronological age. The difference-based approach expresses the deviation directly in years but does not account for systematic age-dependent bias in clock estimates. The residual-based approach accounts for the linear relationship between estimated and chronological age in the study cohort. However, the resulting acceleration values depend on the data used to fit the regression, which may limit their comparability across populations or studies [47,48].

We evaluated the correlation with chronological age, mean absolute error (MAE), and bias for all epigenetic clock models. YingCausAge provides a clear example of why these metrics need to be considered together: despite a strong correlation with chronological age (Pearson r=0.90), the model showed a large negative bias (-64.52 years), indicating substantial systematic underestimation of age in the study cohort. Consequently, the raw difference between estimated epigenetic age and chronological age would be strongly influenced by this systematic offset, complicating its interpretation as a measure of age acceleration. We therefore calculated epigenetic age acceleration for the cross-ethnic analysis as the residuals from a linear regression of estimated epigenetic age on chronological age, fitted to the entire study cohort. This approach quantifies each participant’s deviation from the linear age-related pattern observed in the cohort. However, the resulting acceleration estimates remain dependent on the cohort’s composition and age distribution.

The correlation with chronological age varied across models, with values of 0.52 for YingAdaptAge, 0.70 for YingDamAge, and 0.63 for SystemsAgeMusculoSkeletal. These values indicate moderate associations with chronological age in our cohort, although their interpretation depends on the intended purpose of each model. In particular, SystemsAge was developed to capture aging-related differences across specific physiological systems and heterogeneity in biological aging, rather than to predict chronological age alone [49]. Therefore, chronological age prediction metrics provide useful context for interpreting these measures but should not be used as the sole criterion for evaluating their biological relevance.

We assessed differences in epigenetic age acceleration between the ethnic groups using several complementary methods (Figure 4A). The primary analysis was an ANCOVA adjusted for the phenotypic covariates listed in Figure 1. We considered both FDR-adjusted p-values and eta-squared to evaluate statistical evidence for group differences and their effect sizes, respectively. In addition, we used mutual information (MI) and a random forest classifier to assess how informative individual clock measures were for distinguishing between the groups, using both native and permutation-based feature importance. These methods capture different aspects of the data: ANCOVA assesses group differences conditional on the included covariates, eta-squared quantifies the magnitude of the group effect, MI measures statistical dependence between a clock measure and group membership, and random forest feature importance reflects the contribution of a measure to classification under the fitted model. Agreement across methods provides complementary evidence that a clock measure captures differences between the groups, but does not establish a causal effect of ethnicity.

**Figure 4.**
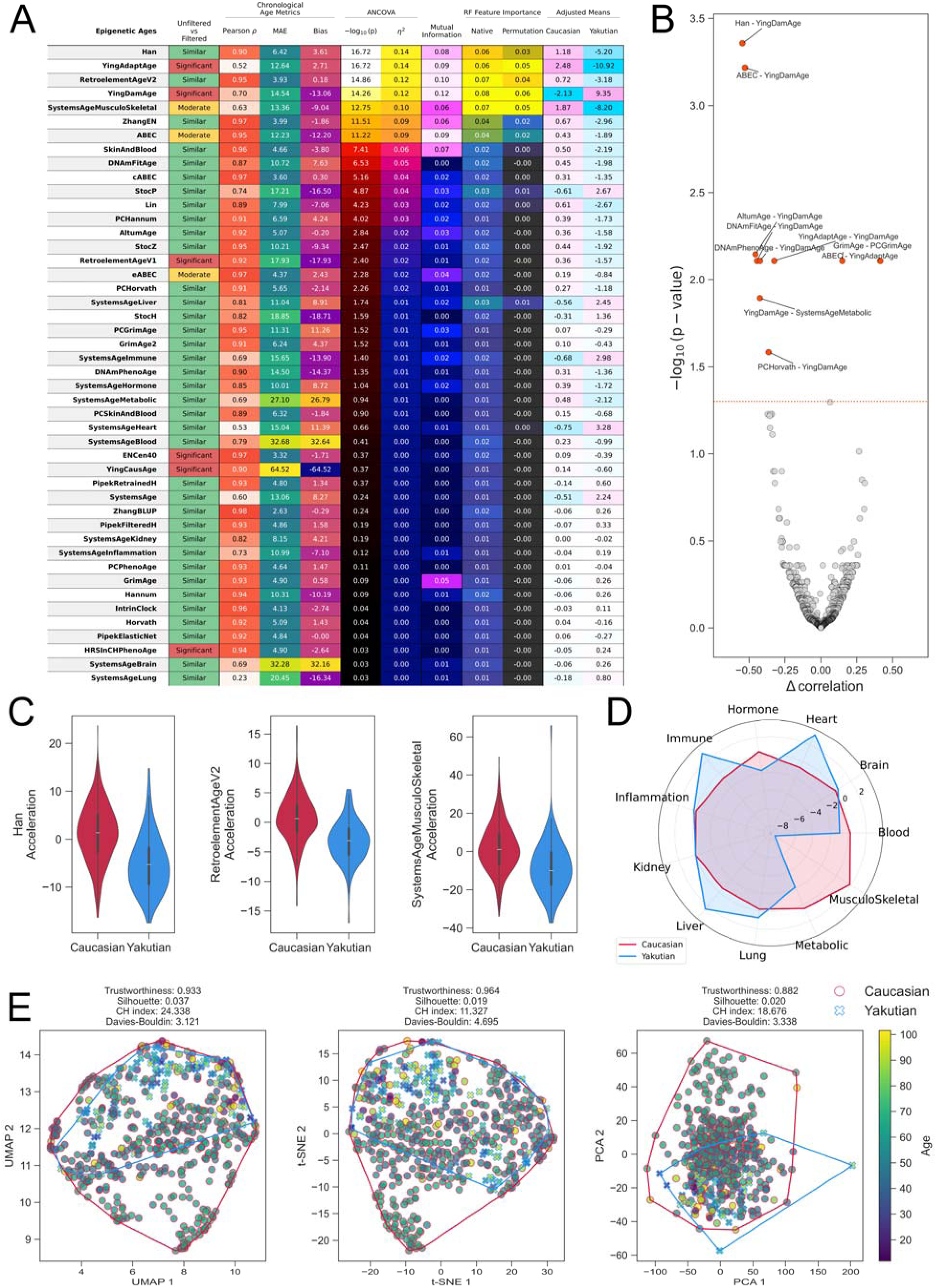
Differences in epigenetic age acceleration between the Caucasian and Yakutian groups. (A) Overview of epigenetic clock models ranked by the strength of evidence for differences between the Caucasian and Yakutian groups. The table summarizes the robustness of each clock to previously studied CpG site filtering (Unfiltered vs. Filtered), chronological age prediction metrics (Pearson’s correlation coefficient, MAE, and bias), ANCOVA results (log-transformed p-values and eta-squared), mutual information, Random Forest feature importance (native and permutation-based), and adjusted mean age acceleration in each group. Cell colors represent the values of the corresponding metrics. (B) Comparison of correlations between epigenetic clocks across the two groups. The x-axis shows the difference in correlation coefficients, and the y-axis shows -log10(p-value). Each point represents a pairwise comparison; red points and labels identify the statistically significant pairs, the horizontal dashed line indicates the p-value threshold of 0.05. (C) Age acceleration violins for Han, RetroelementAgeV2, and SystemsAgeMusculoSkeletal in the Caucasian (red) and Yakutian (blue) groups. (D) Radar plot comparing mean age acceleration across physiological systems assessed by SystemsAge in the Caucasian (red) and Yakutian (blue) groups with each axis representing a physiological system. (E) Two-dimensional representations of the data for UMAP, t-SNE, and PCA methods, from left to right. Each point represents an individual; marker shape indicates study group (circles, Caucasian; crosses, Yakutian), marker color indicates chronological age according to the color scale. Colored outlines show the extent of the point distributions for each group. Trustworthiness, silhouette score, Calinski-Harabasz index, and Davies-Bouldin index are reported above each plot.

The largest ethnic-group differences were observed for Han, YingAdaptAge, RetroelementAgeV2, YingDamAge, and SystemsAgeMusculoSkeletal. For Han, the ANCOVA effect size was 0.14, and the adjusted mean age acceleration was lower in the Yakutian group than in the Caucasian group (-5.20 vs. 1.18 years, respectively). This indicates a shift in the group-level distribution of age acceleration after adjustment for the included covariates, rather than complete separation of individual values. RetroelementAgeV2 showed a similar pattern, with a somewhat smaller effect size (0.12) and adjusted mean age acceleration values of -3.18 years in the Yakutian group and 0.72 years in the Caucasian group. SystemsAgeMusculoSkeletal also showed lower adjusted mean age acceleration in the Yakutian group than in the Caucasian group (-8.20 vs. 1.87 years, respectively), suggesting population differences in the methylation-based measure of musculoskeletal system aging. Both YingAdaptAge and YingDamAge showed strong statistical evidence of differences between the ethnic groups. However, in the preceding comparison of the Unfiltered and Filtered versions, both measures were classified as showing Significant differences. This raises an important interpretative caveat: the observed between-group differences may reflect biological variation, sensitivity to changes in the available CpG sites following additional filtering, or differences in how missing features are handled. In contrast, Han and RetroelementAgeV2 were classified as Similar in the Unfiltered-Filtered comparison, indicating greater robustness to probe filtering and associated differences in feature availability under the evaluation criteria used in this study.

The initial comparison of pairwise correlations between epigenetic clocks across the two ethnic groups identified multiple pairs with differences in correlation coefficients (Figure 4B). However, when these results were considered alongside the preceding assessment of robustness to CpG filtering, only the GrimAge-PCGrimAge pair remained noteworthy. This suggests that the evidence for between-group differences in the correlation structure was limited after accounting for the sensitivity of individual clocks to filtering and handling missing values. However, the absence of statistically significant differences for the other pairs does not establish that their correlations are equivalent across groups; rather, any observed differences did not meet the significance threshold after correction for multiple testing.

Figure 4C shows age acceleration distributions for three selected measures, chosen with consideration of the preceding Unfiltered-Filtered comparison – Han, RetroelementAgeV2, and SystemsAgeMusculoSkeletal. The plots show the distributions of age acceleration in the two ethnic groups. Although the adjusted mean age acceleration values differed between groups, their distributions overlapped substantially, indicating considerable within-group variability and no complete separation of individual values. For all three measures, the adjusted mean age acceleration was lower in the Yakutian group than in the Caucasian group.

The SystemsAge profiles revealed differences between the ethnic groups in methylation-based estimates of aging across physiological systems, particularly in the musculoskeletal and immune systems (Figure 4D). These patterns raise the possibility that differences in physical activity and lifestyle, seasonal exposures, and inflammatory regulation may be relevant to the observed profiles. Previous studies of adult Sakha populations have investigated objectively measured physical activity and its association with cardiometabolic risk factors [50,51], seasonal variation in metabolic health [52], and differences in cytokine levels between residents of Yakutia and Central Russia [53]. These findings provide a basis for considering lifestyle, seasonal influences, and inflammatory characteristics as potential explanations for the observed SystemsAge patterns, although these hypotheses remain to be tested directly.

Dimensionality reduction using UMAP, t-SNE, and PCA did not reveal clear separation of participants by ethnic group (Figure 4E). Silhouette scores were low across all three methods (UMAP=0.037, t-SNE=0.019, and PCA=0.020), indicating weak separation between the groups in the resulting embeddings. Trustworthiness was relatively high for UMAP (0.933) and t-SNE (0.964), and lower for PCA (0.882), suggesting that UMAP and t-SNE better preserved local neighborhood relationships in the two-dimensional representations. The Calinski-Harabasz indices were 24.338 for UMAP, 11.327 for t-SNE, and 18.676 for PCA, while the Davies-Bouldin indices were 3.121, 4.695, and 3.338, respectively. Although these indices favored UMAP relative to the other methods in this analysis, the low silhouette scores indicated that separation between the ethnic groups remained weak. Coloring the embeddings by chronological age also revealed no clear age-related gradient shared across all three methods. Overall, none of the three methods revealed clear ethnic clustering, and chronological age did not appear to define distinct clusters in the two-dimensional representations.

Overall, the results indicate differences in epigenetic age acceleration between the Caucasian and Yakutian groups, despite the absence of clear separation of participants by ethnicity in the reduced-dimensionality spaces. Among the models showing the most pronounced differences between the groups, some clocks were relatively robust to CpG site filtering, whereas others were substantially sensitive to the composition of the input CpG sites and the handling of missing features. This highlights the importance of assessing model sensitivity to input data characteristics before biologically interpreting the found differences. The heterogeneous SystemsAge profile is particularly noteworthy, suggesting that differences between the study populations may affect specific physiological systems rather than manifest as a uniform age acceleration or deceleration across the organism as a whole. Nevertheless, the direction and magnitude of the observed differences depended on the model used, warranting cautious interpretation in light of the characteristics of individual models.

### Ethnic differences in epigenetic metrics

To assess between-ethnicity differences in epigenetic metrics that are not directly expressed in units of chronological or biological age, we applied the same analytical framework as for epigenetic ages. Figure 5A summarizes the results. The first column indicates the robustness of each metric to CpG-site filtering and the associated imputation procedure, as assessed previously (Figure 2). Metrics are ranked by their FDR-adjusted ANCOVA p-values.

**Figure 5.**
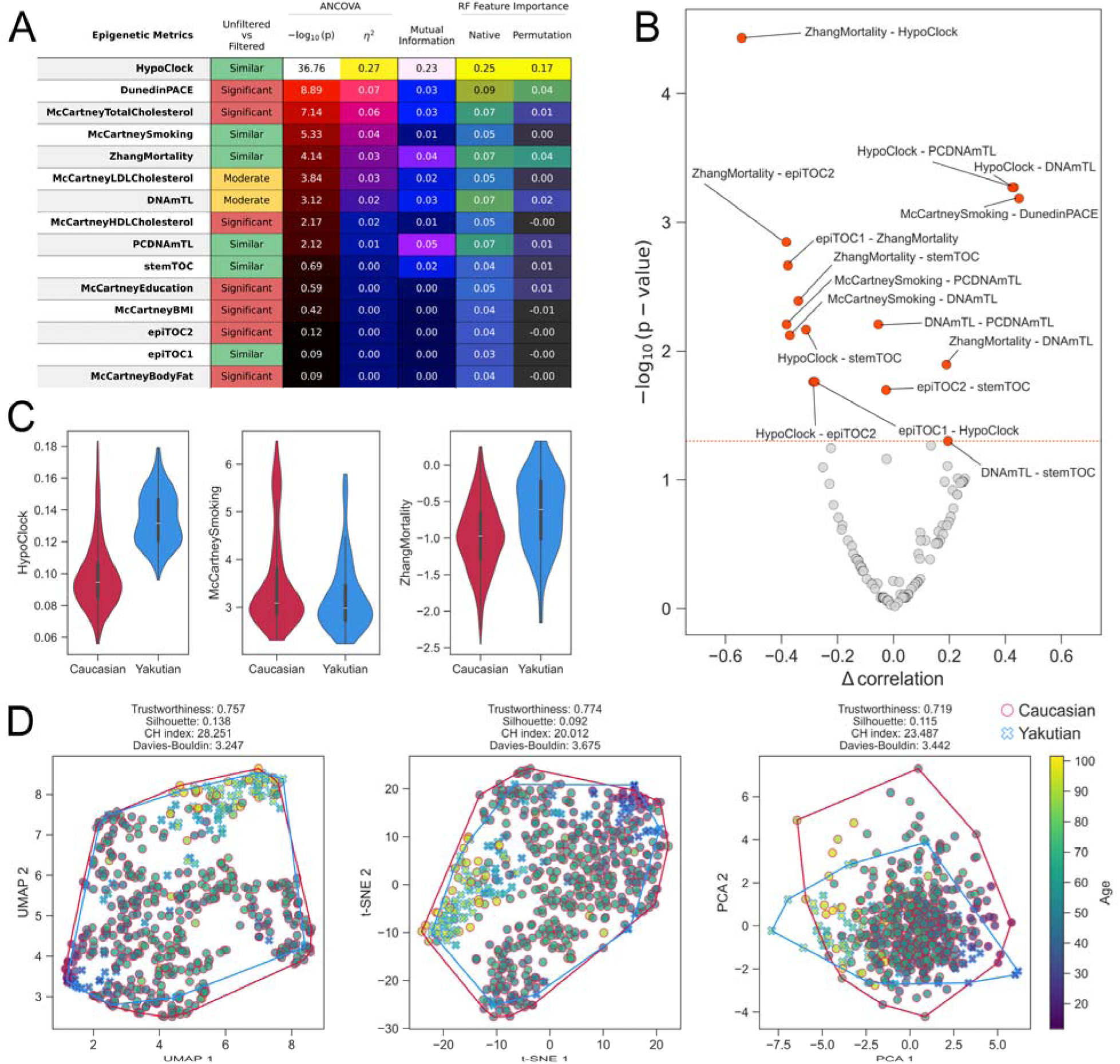
Differences in epigenetic metrics between the Caucasian and Yakutian groups. (A) Overview of epigenetic metrics models ranked by the strength of evidence for differences between the Caucasian and Yakutian groups. The table summarizes the robustness of each clock to previously studied CpG site filtering (Unfiltered vs. Filtered), ANCOVA results (log-transformed p-values and eta-squared), mutual information, and Random Forest feature importance (native and permutation-based). Cell colors represent the values of the corresponding metrics. (B) Comparison of correlations between epigenetic metrics across the two groups. The x-axis shows the difference in correlation coefficients, and the y-axis shows - log10(p-value). Each point represents a pairwise comparison; red points and labels identify the statistically significant pairs, the horizontal dashed line indicates the p-value threshold of 0.05. (C) Epigenetic metrics for HypoClock, McCartneySmoking, and ZhangMortality in the Caucasian (red) and Yakutian (blue) groups as violin plots. (D) Two-dimensional representations of the data for UMAP, t-SNE, and PCA methods, from left to right. Each point represents an individual; marker shape indicates study group (circles, Caucasian; crosses, Yakutian), marker color indicates chronological age according to the color scale. Colored outlines show the extent of the point distributions for each group. Trustworthiness, silhouette score, Calinski-Harabasz index, and Davies-Bouldin index are reported above each plot.

The results of the different analytical methods were generally consistent in identifying the most pronounced differences between the Caucasian and Yakutian groups. HypoClock ranked highest in terms of both ANCOVA statistical significance and effect size, and also showed the highest MI and Random Forest feature importance scores. Two of the three metrics showing the strongest between-group differences, DunedinPACE and McCartneyTotalCholesterol, were classified as having significant differences between Filtered and Unfiltered versions. Because the comparison between these versions involved both CpG-site exclusion and model-specific imputation of missing features, the observed differences may partly reflect these processing choices. In contrast, HypoClock was classified as relatively robust to this procedure, making it particularly noteworthy in terms of both effect magnitude and robustness.

In the implementation used in this study, HypoClock is calculated as one minus the mean methylation beta value across 678 solo-WCGW CpG sites; thus, higher scores indicate more pronounced hypomethylation at these sites [54]. HypoClock was proposed as a mitotic-like epigenetic marker, but its ability to reflect cell proliferation in normal tissues appears limited. In the original study, its estimates were not significantly correlated with literature-based estimates of stem cell division rates. The observed between-group difference may therefore reflect variation in methylation patterns at these sites, potentially related to methylation maintenance, cellular composition, or other biological characteristics, rather than directly indicating differences in cell proliferation.

Among the metrics relatively robust to CpG-site filtering and the associated imputation procedure, between-group differences were observed for McCartneySmoking and ZhangMortality (Figure 5A), although the effect sizes were substantially smaller than that for HypoClock. For McCartneySmoking, eta-squared was 0.04, while no between-group differences in smoking status were detected in our cohort (Figure 1C). This discrepancy is noteworthy because DNA methylation may reflect not only current smoking status but also the duration and intensity of tobacco exposure and the time elapsed since smoking cessation. Studies have shown that smoking-associated methylation patterns vary with cumulative exposure and may partially reverse after cessation, with the extent and timing of recovery depending on exposure history [55,56]. Thus, the observed difference in McCartneySmoking despite no detected difference in current smoking status may reflect differences in past smoking exposure or other factors associated with DNA methylation.

The correlation analysis revealed between-group differences not only in individual metric values but also in the relationships among metrics (Figure 5B). Many metric pairs showing between-group differences in correlation included metrics that were sensitive to CpG-site filtering, highlighting the importance of accounting for data-processing effects when interpreting these results. However, differences in correlations were also observed for pairs in which both metrics were classified as relatively robust to filtering, including pairs involving HypoClock, ZhangMortality, PCDNAmTL, and stemTOC. Thus, the robustness of individual metrics to filtering does not necessarily ensure that their interrelationships remain stable across groups. These findings may reflect differences in how epigenetic metrics co-vary between groups, even when the individual metrics are relatively robust to changes in the set of CpG sites used.

There are more epigenetic metrics, which remain relatively robust to additional CpG-site filtering and the associated imputation procedure. One of them is ZhangMortality, although its effect size was smaller than that observed for HypoClock (eta-squared=0.03). As shown in Figure 5C, ZhangMortality values were shifted toward higher values in the Yakutian group than in the Caucasian group. DNA methylation signatures have previously been shown to predict all-cause mortality, supporting the interpretation of ZhangMortality as an epigenetic measure associated with mortality risk rather than a direct measure of participants’ actual mortality [57]. The observed between-group difference may therefore reflect variation in biological and environmental factors captured by this metric, potentially including differences in health status and cumulative exposure to risk factors. However, there are no substantial differences in life expectancy in considered regions according to official data [58]. It means that higher ZhangMortality values in the Yakutian group should not be interpreted directly as evidence of lower life expectancy or higher actual mortality in this group. Rather, they indicate a between-group difference in an epigenetic profile associated with mortality risk, warranting further investigation in relation to clinical, behavioral, and environmental factors.

Dimensionality reduction using UMAP, t-SNE, and PCA did not reveal a clear separation between the Caucasian and Yakutian groups (Figure 5D). The group distributions overlapped substantially, and silhouette coefficients were low (0.138 for UMAP, 0.092 for t-SNE, and 0.115 for PCA). Trustworthiness values were 0.757, 0.774, and 0.719, respectively, indicating moderate preservation of local structure in the two-dimensional projections. However, the plots showed a visually discernible pattern with respect to chronological age: participants of different ages were not distributed entirely randomly across the projected space, and certain regions contained higher concentrations of participants from particular age categories. This visual observation is limited to epigenetic metrics, not to epigenetic ages (Figure 4E).

Overall, the analysis revealed heterogeneous between-group differences across epigenetic metrics. The most pronounced difference was observed for HypoClock, which was also relatively robust to additional CpG-site filtering and the associated imputation procedure. These findings make HypoClock a particularly informative candidate for further investigation of the biological factors underlying between-group variation in DNA methylation patterns. Differences in McCartneySmoking and ZhangMortality were smaller but remain of interest, as these metrics may capture cumulative exposures and complex risk-related characteristics that are not fully reflected in the phenotypic variables assessed in this study. Finally, correlation analysis and dimensionality reduction suggested that between-group differences were not limited to individual metrics but may also involve their interrelationships. Although the visualizations did not reveal clear group separation, differences in correlation patterns and a visually discernible age-related structure in the projected data warrant further investigation.

## Discussion

In this study, we assessed the applicability and performance of 61 epigenetic clocks and metrics to DNA methylation data generated using the Illumina EPICv1 platform and investigated differences between the Caucasian and Yakutian groups. Our results showed that the ability to calculate a metric does not necessarily imply that its estimates are robust to CpG site filtering and the associated changes in the handling of missing features. The observed between-group differences varied across clocks and metrics and did not support a uniform pattern of accelerated or decelerated aging in either group. These findings highlight the importance of jointly evaluating the technical robustness and biological interpretability of epigenetic metrics before applying them in new populations.

Applying published epigenetic models to new cohorts requires assessing not only the availability of the required CpG sites but also the robustness of the resulting estimates to data processing choices. The presence of all required sites on a platform does not guarantee that they will be retained after quality control and additional filtering, while high correlations between estimates do not necessarily imply close agreement. Studies comparing DNA methylation data across Illumina platforms have demonstrated that preprocessing choices and array-related differences can affect the comparability of methylation measurements and epigenetic age estimates [16,17,59]. The importance of probe coverage is further illustrated by an evaluation of existing epigenetic clocks on EPICv2: despite retaining strong correlations with chronological age, estimates from models restricted to the probes available on this array were substantially distorted [15]. Although these findings cannot be directly extrapolated from EPICv2 to EPICv1, they highlight the need to assess each model in the context of the specific platform and processing pipeline used. Moreover, chronological age prediction accuracy, biological interpretability, and suitability for cross-population comparisons represent distinct aspects of model performance. Consistent with this distinction, an analysis of NHANES data identified differences in the performance of DNA methylation-based predictors across racial and ethnic groups and between sexes, although the magnitude of these differences varied by predictor type [20]. Similarly, a worldwide analysis of epigenetic age acceleration found that different clocks often yielded inconsistent results and that the contributions of geography, ethnicity, and health status were difficult to disentangle [21].

In our study, sensitivity to data processing depended not only on the proportion of required CpG sites available on the array, but also on the identity of the excluded sites, their contribution to individual models, and the methods used to handle missing features. For example, YingCausAge had incomplete coverage on the EPICv1 platform even before additional filtering, whereas YingAdaptAge and YingDamAge showed substantial differences between the unfiltered and filtered versions despite initially having complete coverage of their required CpG sites. RetroelementAgeV1 was also sensitive to processing, although all of its required sites were initially available. The importance of QC decisions and missing values handling for epigenetic clock estimates is supported by a recent study comparing different imputation methods for methylation values removed during QC [18]. However, the comparison of unfiltered and filtered versions in our study captures the combined effects of additional CpG filtering and the associated handling of missing features.

The consistency of estimates across processing pipelines cannot be assessed on the basis of correlation alone. Pearson correlation coefficient quantifies the strength of a linear relationship but does not establish whether the values themselves agree or whether systematic bias is present. Correlation should therefore be complemented by an assessment of bias and measures of agreement [45,46]. In our study, high correlations of some metrics coexisted with deviations of regression slopes and intercepts, as well as reduced concordance. This indicates that preserving the relative ranking of participants does not necessarily ensure comparability of absolute estimates. This distinction is particularly relevant to between-group comparisons, because systematic shifts or changes in the scale of estimates can influence the magnitude and interpretation of observed group differences.

Selecting a strategy for handling potentially unreliable CpG sites involves a trade-off, and no single approach is optimal in all settings. Retaining the original measurements avoids introducing imputed values and preserves the observed methylation signal, but may also retain technically unreliable measurements. Excluding such sites may reduce the influence of unreliable measurements, but can also remove potentially informative signals and, when features required by a model are no longer available, necessitate imputation or other assumptions about missing data. Technical robustness should also be distinguished from biological relevance: stability across processing approaches does not establish that a metric captures its intended biological process, while sensitivity to filtering does not, by itself, demonstrate the absence of a biological signal. Nevertheless, processing sensitivity introduces additional uncertainty into the interpretation of between-group differences and should be considered when selecting metrics for cross-population comparisons.

Between-group differences in epigenetic age varied across metrics, consistent with the fact that epigenetic clocks are designed to predict different outcomes or capture distinct aspects of aging, including chronological age, phenotypic state, mortality risk, the pace of aging, and specific molecular features [3]. Differences in the direction and magnitude of effects across models therefore do not necessarily indicate that one model is incorrect; they may reflect differences in target variables, training data, and the CpG sites used. Among the most pronounced between-group differences in our study were those observed for the Han and RetroelementAgeV2 clocks, both of which were relatively robust to additional filtering. Han is a 65-CpG clock developed to predict chronological age from whole-blood DNA methylation data [60]. Accordingly, differences in its residual age acceleration should be interpreted as deviations of predicted age from the value expected under the regression model fitted to our study sample, rather than as direct evidence of differences in a specific aging mechanism. RetroelementAgeV2 is based on methylation at CpG sites associated with retroelements and captures an epigenetic signal distinct from those targeted by many conventional clocks [61]. YingAdaptAge and YingDamAge also showed pronounced between-group differences; however, their estimates were sensitive to data preprocessing, which limits confidence in the biological interpretation of these findings. These clocks were developed to capture distinct aspects of aging-related adaptation and damage rather than to serve as interchangeable measures of a single underlying process [13].

The method used to calculate epigenetic age acceleration also needs to be considered when interpreting these findings. For age-predicting clocks, we defined age acceleration as the residual from a regression of predicted epigenetic age on chronological age fitted across the entire study sample. These residuals represent deviations from the age relationship estimated in that particular cohort and may therefore depend on its composition and age distribution. A negative residual for an individual age clock indicates that the predicted age is lower than expected according to the fitted regression model; it does not, by itself, establish that the corresponding group is biologically younger overall [47].

The system-specific SystemsAge scores provide an opportunity to further examine the heterogeneity of between-group differences. In our study, the largest difference was observed for SystemsAgeMusculoSkeletal, with differences also detected in other systems, including the immune system. These findings can be considered in the context of system-specific aging, which recognizes that different physiological systems may show distinct patterns of age-related change and associations with health outcomes [49]. However, our results do not identify the factors underlying this profile, as relevant behavioral, clinical, and environmental characteristics were not comprehensively assessed.

Studies of adult Sakha populations suggest that physical activity and cardiometabolic health are potential areas for further investigation of the factors associated with these differences. Objectively measured physical activity was associated with smaller waist circumference and less pronounced clustering of cardiometabolic risk factors among men and in the overall sample, but not among women [51]. A separate study characterized physical activity and sedentary behavior among Yakut adults and reported sex-related differences in activity patterns, underscoring the importance of considering lifestyle when investigating health in this population [50]. Seasonal variation in metabolic and endocrine parameters has also been documented among adult Yakuts. Studies have reported seasonal changes in basal metabolic rate and thyroid hormone levels, as well as seasonal variation in metabolic health, with some patterns differing according to age, sex, and lifestyle [52,62–64]. These findings highlight the relevance of seasonal and behavioral context when investigating population differences, but they do not establish an explanation for the SystemsAge differences observed in the present study.

Another potential avenue for interpreting these findings concerns inflammatory regulation. A study directly comparing residents of Yakutia and Central Russia identified statistically significant differences in the mean levels of 17 cytokines, most of which had higher mean values in the Yakutian cohort. However, no statistically significant between-group difference in age acceleration was detected using the SImAge inflammatory aging clock [53]. This finding illustrates that differences in individual inflammatory markers do not necessarily translate into detectable differences in an integrated measure of immunological aging. Taken together, these studies suggest that physical activity, seasonal variation in metabolic and endocrine function, and inflammatory profiles warrant further investigation in relation to system-specific epigenetic aging measures. Their potential contribution to the differences observed in our study, however, needs to be evaluated using measurements collected directly from the participants.

The pronounced between-group difference in HypoClock, together with its relative robustness to additional filtering, raises questions about the biological nature of this signal. Hypomethylation at solo-WCGW CpG sites within partially methylated domains has been proposed as a marker of accumulated mitotic history [65]. Subsequent experiments in primary human cells provided direct evidence that methylation at these sites progressively decreases with cell division [66]. However, this association does not establish that HypoClock captures mitotic history equally well across tissues and physiological states. In a comparative analysis of mitotic-like clocks, HypoClock did not show a statistically significant correlation with published estimates of stem cell division rates in normal tissues, and cellular heterogeneity was identified as an important consideration [54]. Therefore, the between-group difference observed in our study should not be interpreted as direct evidence of differences in cell turnover or overall biological age. Instead, it may reflect differences in DNA methylation maintenance, blood cell composition, or other biological and environmental factors. HypoClock is therefore of interest as a relatively processing-robust marker of between-group differences, but the biological basis of this signal requires independent validation.

The between-group difference in the McCartneySmoking score, despite the absence of a statistically significant difference in current smoking status, highlights that an epigenetic smoking signature and self-reported current smoking status may capture different aspects and time windows of exposure. Smoking-associated DNA methylation signatures are related to exposure intensity and duration and may change following smoking cessation, with the rate of reversal depending on prior exposure [55]. Consequently, the absence of a difference in current smoking status does not exclude differences in past exposure. Nevertheless, the McCartneySmoking difference alone does not establish that smoking histories differed between groups, because DNA methylation associations may also be influenced by cellular heterogeneity and other potential confounders [67].

Similar caution is warranted when interpreting ZhangMortality. Higher values of this measure in the Yakutian group indicate a difference in the DNA methylation profile associated with mortality risk, but do not demonstrate higher actual mortality among participants. The original signature was developed and validated using population cohorts with follow-up mortality data [57]. It captures a methylation pattern associated with mortality risk but does not identify the specific diseases, exposures, or other factors underlying the between-group difference observed in our study. Moreover, prognostic performance established in the original cohorts cannot be assumed to transfer unchanged to populations with different characteristics and distributions of risk factors. More broadly, epigenetic surrogates may capture accumulated information associated with past exposures and health status that does not correspond directly to a currently measured phenotype. They should therefore complement, rather than replace, direct assessment of exposures and clinical outcomes.

The observed differences also do not allow us to determine the extent to which they are associated with genetic background, environmental conditions, lifestyle, sociodemographic characteristics, or health status. These factors may be interrelated and may influence DNA methylation and epigenetic aging measures in different ways, complicating the interpretation of population differences [68,69]. The geographical and climatic context of Yakutia may be relevant when considering seasonal activity patterns, metabolic regulation, and inflammatory processes. However, studies of adult Sakha populations indicate that physical activity, cardiometabolic risk factors, and seasonal variation in health-related parameters differ according to lifestyle and other individual characteristics [50–53]. These factors therefore represent plausible directions for further investigation, but their contribution to the differences observed in our study needs to be assessed using directly measured participant-level data.

Several limitations should be considered when interpreting the results. First, the study had a cross-sectional design; therefore, the observed associations cannot establish causal relationships or characterize individual aging trajectories. Second, the groups differed in sample size and age distribution, which may have affected the estimation and statistical significance of between-group differences. The Caucasian group included participants from Central Russia and Siberia, their combination in the main analysis may include potential regional heterogeneity. Third, although ANCOVA accounted for several available phenotypic and sociodemographic covariates, residual confounding cannot be excluded. In particular, genetic data were unavailable, preventing direct assessment of genetic ancestry and limiting our ability to distinguish its potential contribution from those of environmental and lifestyle factors. Information on smoking and other participant characteristics was also insufficient to capture all aspects of cumulative exposure and health status. Fourth, the comparison of the unfiltered and filtered versions reflected the combined effects of CpG-site filtering and the associated changes in the handling of missing model features; consequently, the contribution of each component could not be evaluated separately. Finally, the findings were not independently validated in an external cohort. These limitations warrant caution in the interpretation of the observed associations and restrict the conclusions that can be drawn about their biological basis and underlying mechanisms.

Our findings highlight the need to evaluate the applicability of epigenetic metrics before using them in cross-population comparisons. Such evaluation should consider the availability of required CpG sites on the target platform, the effects of excluding potentially problematic probes, and the methods used to handle missing features. Previous studies have shown that array platforms and preprocessing choices can influence epigenetic clock estimates and their comparability across datasets [16,18,59]. An important next step is to independently validate the metrics that showed the most pronounced and technically robust between-group differences, preferably in cohorts with adequate representation across age ranges and population groups.

Additional information on genetic ancestry, smoking history, physical activity, seasonal exposures, inflammatory markers, blood cell composition, and clinical status would help clarify potential sources of variation. Longitudinal measurements would further allow the temporal reproducibility of the observed associations to be assessed and their relationships with changes in health status to be investigated.

Overall, between-group differences in epigenetic metrics were heterogeneous and depended on the specific metric, with some results also sensitive to data processing. These findings underscore the importance of evaluating both technical robustness and biological interpretability in the populations in which epigenetic biomarkers are intended to be used. The observed differences do not support the conclusion that either group ages faster or slower overall. Instead, they demonstrate the need to establish the applicability and interpretability of individual epigenetic metrics in specific population settings before drawing comparative conclusions.

## Methods

### Study population

The cross-sectional study analyzed whole blood DNA methylation data from the participants recruited in three regions of Russia: Central Russia (Nizhny Novgorod region), Siberia (Novosibirsk region) and the Republic of Sakha (Yakutia). Following sample-level quality control, the analytical sample comprised 545 participants: 82 from Central Russia, 362 from Siberia and 101 from Yakutia. Participants from Central Russia (n=82) and Siberia (n=362) were combined into a single group, hereafter referred to as the Caucasian group (n=444) for the principal comparison with the Yakutian group (n=101). Genetic ancestry was not directly measured.

The Central Russian and Yakutian samples were previously described in a study [27], which reported the recruitment procedures, eligibility criteria, and characteristics of the original cohort. The Siberian participants were recruited as part of the multicenter HAPIEE Project. A population cohort (n=9360, men and women, aged 45-69) was examined in Novosibirsk at baseline in 2003/05 and re-examined twice in 2006/08 and 2015/18; a random sample was selected for epigenetic studies. The recruitment procedures, cohort profile, study protocol and the samples selection procedures were reported previously [70–72].

Data collected for each participant included chronological age, sex, clinical characteristics, and sociodemographic variables. Clinical characteristics included hypertension and diabetes mellitus type 2. Hypertension was coded as Yes if blood pressure was ≥140/90 mmHg or if the participant was receiving antihypertensive treatment during the last two weeks; otherwise, it was coded as No. Diabetes mellitus was coded as Yes if blood glucose was >7 mmol/L or if the participant had a history of T2DM and was receiving antidiabetic treatment; otherwise, it was coded as No. Smoking status was determined based on current tobacco use: participants who smoked at least one cigarette per day at the time of the study were classified as Yes, while all other participants were classified as No. Sociodemographic characteristics included educational level and marital status. Educational level was categorized as Higher, indicating completion of a university degree, and Other, encompassing all other educational levels. Marital status was categorized as Single or Married/Cohabiting, with the latter category including participants who were married or living with a partner. Participants with chronic diseases were in a stable clinical condition. Participants with acute conditions of chronic diseases at the time of enrollment were excluded and examined when possible at postponed visit.

The Central Russian and Yakutian samples were collected as part of a study approved by the local ethics committee of Nizhny Novgorod State University (protocol No. 11 dated 26 October 2022). All participants or their legal representatives provided written informed consent, including consent for the processing of personal data, with confidentiality ensured [27]. The study protocol in Siberia was approved initially and for the following stages by ethical committee in the Research Institute of Internal and Preventive Medicine – Branch of the Institute of Cytology and Genetics, SB RAS (Protocol № 1 dated 14 March 2002; Protocol №.12 dated 08 December 2020; Protocol №20 dated 13 November 2026). All participants provided written informed consent. Both studies were conducted in accordance with the principles of the 1964 Declaration of Helsinki and its subsequent amendments.

### DNA methylation data and preprocessing

DNA methylation was profiled in whole-blood samples using the Illumina Infinium MethylationEPIC BeadChip microarray (version 1; EPICv1). For the Central Russian and Yakutian samples, DNA was extracted using the phenol-chloroform method, quantified using the Qubit dsDNA BR Assay (Thermo Fisher Scientific), and 250 ng of DNA were subjected to bisulfite conversion using the EpiMark Bisulfite Conversion Kit (New England Biolabs), as previously described [27]. Raw methylation data were generated as IDAT files containing signal intensities from the red and green channels. For the Siberian samples, genomic DNA was isolated from whole blood cells by phenol-chloroform extraction and stored at minus 70°C until further laboratory analysis. Whole blood DNAm profiling was performed using Illumina Infinium MethylationEPIC BeadChip microarrays (EPICv1) following the manufacturer’s recommended protocol (Illumina Inc, San Diego, USA). The arrays were scanned using the iScan Microarray Scanner with autoloader (Illumina Inc, San Diego, USA) to produce the raw signal intensities files (.idat files) in accordance with standard operating procedures [71,72].

The raw IDAT files were processed with R (version 4.5.2) SeSAMe package (version 1.28.1) [43]. For each sample, the openSesame preprocessing pipeline was applied with the prep=“CDB” setting. This procedure includes Infinium-I probe channel inference, nonlinear dye-bias correction, and NOOB (normal-exponential out-of-band) background correction. No additional normalization of beta-value distributions across samples (e.g., quantile or functional normalization) was performed. The resulting methylation beta values ranged from 0 to 1.

Quality control at the sample level was performed using SeSAMe metrics, including the fraction of probes failing detection (fraction of failed probes), mean signal intensity, bisulfite conversion score (GCT score), SeSAMe processing status, and agreement between reported and inferred sex. Samples were excluded if they met at least one of the following criteria: a fraction of probes failing detection greater than 15%; mean signal intensity below the 5th percentile; GCT score above the 95th percentile of the corresponding technical subset; SeSAMe processing failure; or disagreement between reported and inferred sex. Samples with a failure rate greater than 5% but not exceeding 15% were retained in the analysis and flagged for reduced quality. After applying these quality control criteria, 120 of the 665 initial samples were excluded, and 545 were retained for further analyses.

Two probe-level input datasets were constructed from the same preprocessed methylation data and contained identical participants. The Unfiltered dataset retained all CpG probes before the additional probe-exclusion stage. The Filtered dataset excluded probes identified by the specified annotation-based filters and probes with missing beta values in more than 5% of retained participants. These labels refer to the additional probe-filtering stage and do not distinguish samples that underwent versus did not undergo sample-level quality control. Based on the filtering procedure, 318 CpG sites were removed based on the missingness criterion, as well as 66532 sites based on the annotation lists. Consequently, the Unfiltered version contained 862927 CpG probes, whereas the Filtered version contained 796077 CpG probes.

### Epigenetic clocks and other methylation-based metrics

We calculated 61 DNA methylation-based measures, including models that estimate age in years, as well as aging-related and health-related characteristics expressed in other units. All measures were calculated separately for Unfiltered and Filtered input data using the pyaging library (version 0.1.30), which provides optimized implementations of published models for the analysis of DNA methylation data [42]. The number and composition of the CpG sites required for calculation varied across models. Some required sites were not represented on the platform or had been removed during the filtering procedure. Missing input features were handled using the procedures provided by the respective model implementations in pyaging.

### Assessment of CpG filtering effects

The comparison was performed for epigenetic clocks and other DNA methylation-based measures calculated using the Unfiltered and Filtered datasets for the same participants. For each pair of results, we assessed the agreement between the two datasets and characterized the nature of any differences. Only observations for which the corresponding measure was available in both datasets were included in the analysis. Hereafter, the values of each measure obtained from the Unfiltered and Filtered datasets are denoted as *U_i_* and *F_i_*, respectively, where *i* is the participant index and *n* is the number of paired observations.

To estimate relative bias and errors, we used symmetric normalization, which does not require either of the compared datasets to be selected as a reference. The normalization coefficient was calculated as the average of the mean absolute values of the measure in the two datasets:

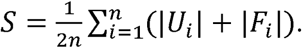

Relative Bias was defined as the mean signed difference between the Filtered and Unfiltered values, normalized by S:

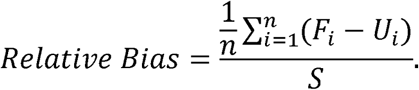

A positive Relative Bias indicated higher values of the measure in the Filtered dataset, whereas a negative Relative Bias indicated higher values in the Unfiltered dataset.

The magnitude of the differences between the two datasets was assessed using the Relative Mean Absolute Error (Relative MAE):

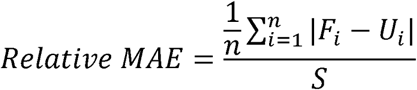

and the Relative Root Mean Squared Error (Relative RMSE):

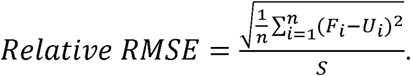

Unlike Relative Bias, these metrics quantify the magnitude of the discrepancies regardless of their direction. All three relative metrics were calculated as dimensionless quantities; when expressed as percentages, their values were multiplied by 100.

To assess the strength of the linear association between the results obtained from the two datasets, we calculated the Pearson correlation coefficient:

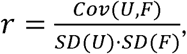

where *Cov*(*U*,*F*) is the covariance between the values obtained from the two datasets, and *SD*(*U*) and *SD*(*F*) are their respective standard deviations.

Additionally, we performed a linear regression of the Filtered values on the Unfiltered values:

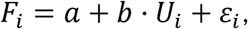

where *a* is the intercept, *b* is the slope, and ε*_i_* i is the residual for the i-th observation. The deviation of the slope from unity (Slope Deviation) was calculated as:

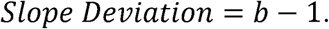

The Relative Intercept was defined as the ratio of the regression intercept to the scaling factor:

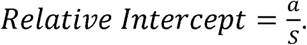

Together, these metrics were used to characterize the linear association between the two datasets and identify potential differences in the slope and intercept of their relationship, reflecting changes in scale and systematic additive shifts.

To compare the variability of measure values between the two datasets, we calculated the standard deviation ratio (SD Ratio):

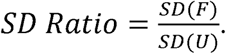

A value close to one indicated comparable variability in the two datasets, whereas a deviation from one indicated a difference in variability between the Unfiltered and Filtered results.

To assess the association between the magnitude of the differences and the magnitude of the measurements, we calculated Spearman’s rank correlation coefficient between the absolute differences and the mean absolute values for each participant (Residual magnitude rho):

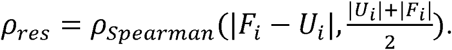

A positive correlation indicated a tendency for absolute differences between versions to increase with the magnitude of the measurements, thereby potentially indicating heteroscedasticity.

Overall agreement between the two datasets was assessed using Lin’s concordance correlation coefficient (CCC), which accounts for both the strength of the linear relationship and the deviation of observations from the line of perfect agreement:

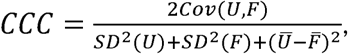

where Ū and *F̄* are the mean values of the measure in the Unfiltered and Filtered datasets, respectively.

To comprehensively characterize the differences between the Unfiltered and Filtered results, we considered eight interpretation characteristics reflecting different aspects of agreement: Bias, Error, Correlation, Slope, Intercept, Scale, Heteroscedasticity, and Agreement. All eight characteristics were assigned equal weight.

Bias was considered potentially problematic when the absolute value of Relative Bias exceeded 0.05. Error was considered problematic if either Relative MAE exceeded 0.10 or Relative RMSE exceeded 0.20; accordingly, errors were considered small only when both conditions were met simultaneously: Relative MAE ≤ 0.10 and Relative RMSE ≤ 0.20. Correlation was considered insufficient when the Pearson correlation coefficient was below 0.95. Deviations in the slope (Slope) and relative intercept (Intercept) of the regression relationship were considered potentially problematic when the absolute values of Slope Deviation and Relative Intercept exceeded 0.05, respectively. Differences in scale (Scale) were considered potentially problematic when the SD Ratio deviated from one by more than 0.10. Heteroscedasticity was considered potentially present when the absolute value of Residual magnitude rho exceeded 0.50. Finally, overall agreement (Agreement) was considered insufficient when the CCC was below 0.95.

For each measure, we counted the number of problematic characteristics. Measures with zero or one problematic characteristic were classified as showing Similar results; those with two or three were classified as showing Moderate differences; and those with more than three were classified as showing Significant differences. All threshold values were used as study-specific interpretation criteria rather than as universal thresholds for statistical significance.

### Calculation of epigenetic age acceleration

To calculate epigenetic age acceleration, we used a regression-based approach relying on linear regression residuals. For each model, we separately fitted a linear regression of epigenetic age on chronological age in the entire study cohort. Regression residuals were used as an indicator of age acceleration and reflected the deviation of an individual’s epigenetic age estimate from the value predicted by the regression model for a given chronological age. Positive residuals were interpreted as epigenetic age acceleration (epigenetic age higher than expected for a given chronological age), whereas negative residuals were interpreted as epigenetic age deceleration (epigenetic age lower than expected). Thus, the resulting values characterize each participant’s deviation from the age-related trend observed in the study cohort, rather than the absolute difference between epigenetic and chronological age.

### Statistical analysis of ethnic differences

To assess differences in epigenetic measures between the Caucasian and Yakutian groups, an analysis of covariance (ANCOVA) was performed. A separate linear model was fitted for each measure, with ethnic group as the main factor and chronological age, sex, educational level, marital status, hypertension, diabetes, and smoking status included as covariates. This approach allowed us to assess between-group differences while accounting for the potential influence of these demographic and clinical characteristics. Associations between categorical phenotypic variables were assessed using the chi-square test of independence. Cramer’s V was calculated to quantify the strength of the observed associations. P-values were adjusted for multiple comparisons using the Benjamini-Hochberg procedure with 0.05 significance threshold.

For each measure, estimated marginal means (adjusted means) were calculated to represent the expected values in each group after adjustment for the covariates included in the model. Between-group differences were evaluated statistically, and the effect size associated with ethnic groups was estimated using partial eta-squared. To account for multiple comparisons, p-values were adjusted using the Benjamini-Hochberg procedure [73]. Differences with FDR-adjusted p-values < 0.05 were considered statistically significant.

To further assess the relationship between epigenetic measures and ethnic group affiliation, as well as their ability to distinguish between the study groups, mutual information (MI) and Random Forest methods were used [74,75]. The input features consisted of either epigenetic age acceleration values or epigenetic metrics, which were analyzed separately. MI was calculated using the mutual_info_classif function from the scikit-learn library (version 1.8.0) [76] to assess the statistical dependence between each individual epigenetic feature and a participant’s group affiliation (Caucasian or Yakutian). Random Forest (scikit-learn version 1.8.0) was used to classify participants into the two groups based on the corresponding sets of epigenetic features. Stratified splits were used that accounted for the distribution of participants across four age bins (quantile-based discretization), two ethnic groups, and two sexes. Classification performance was evaluated using Balanced Accuracy and macro-averaged F1-score. For models based on epigenetic age acceleration values, the Balanced Accuracy and macro F1-score were 0.691 and 0.732, respectively. For models based on epigenetic metrics, the corresponding values were 0.733 and 0.754, respectively. The importance of individual measures for classification was assessed using two approaches: the built-in feature importance measure of the Random Forest model and permutation importance, which quantifies the decrease in model performance after randomly shuffling the values of a given feature.

Differential correlation analysis was performed to assess differences in correlation patterns among epigenetic measures between the Caucasian and Yakutian groups. The analysis was conducted separately for two types of input variables: epigenetic age acceleration values and epigenetic metrics. Pairwise Spearman’s rank correlation coefficients were calculated separately for each group across all measures included in the corresponding analysis. No additional covariate adjustment was applied before calculating the correlation coefficients. For epigenetic clocks, 46 models were included, resulting in 1035 pairwise correlation comparisons. For epigenetic metrics, 15 models were included, resulting in 105 pairwise comparisons. Differences between the corresponding correlation coefficients were assessed using a Fisher’s r-to-z transformation-based test for independent correlations, taking the sample sizes of the two groups into account. The Benjamini-Hochberg procedure was applied separately to the two sets of comparisons (epigenetic clocks and epigenetic metrics). Differences with FDR-adjusted p-values < 0.05 were considered statistically significant.

To visually examine the distribution of participants in the multidimensional space defined by the epigenetic measures and to assess the separation of ethnic groups, three dimensionality reduction methods were applied: principal component analysis (PCA), uniform manifold approximation and projection (UMAP), and t-distributed stochastic neighbor embedding (t-SNE) [77–79]. Two sets of input features were analyzed separately: epigenetic age acceleration values and epigenetic metrics. Since all epigenetic age estimates were expressed in years, no additional scaling was applied to these features. In contrast, epigenetic metrics were standardized using the StandardScaler implementation from scikit-learn to account for differences in their measurement scales and units. PCA and t-SNE were implemented using scikit-learn (version 1.8.0), while UMAP was implemented using the umap-learn package (version 0.6.0). All methods were applied using their default parameter settings to obtain two-dimensional representations of the data. Four metrics were calculated to quantitatively assess the resulting embeddings. Trustworthiness was used to evaluate the preservation of local structure when projecting the original multidimensional data into two dimensions [80]. The silhouette score, Calinski-Harabasz index, and Davies-Bouldin index were used to assess the separation of the Caucasian and Yakutian groups in the resulting two-dimensional space [81–83]. Higher silhouette scores and Calinski-Harabasz index values, together with lower Davies-Bouldin index values, indicated greater separation between the groups.

## Data availability statement

Data on calculated epigenetic models are available in the Supplementary Tables. Raw DNA methylation data are available upon reasonable request from the corresponding author. The raw data of the Siberian sample are not publicly available due to the ethical restrictions and project regulations.

## List of abbreviations

ANCOVA: analysis of covariance;
BMI: body mass index;
CCC: concordance correlation coefficient;
DNA: deoxyribonucleic acid;
DNAm: DNA methylation;
FDR: false discovery rate;
MAE: mean absolute error;
MI: mutual information;
PCA: principal component analysis;
QC: quality control;
RMSE: root mean squared error;
SBE: single-base extension;
SD: standard deviation;
SNP: single-nucleotide polymorphism;
t-SNE: t-distributed stochastic neighbor embedding;
UMAP: uniform manifold approximation and projection.

## Author’s contributions

Conceptualization: AK, IY, VM, AR, MI, SM; Methodology: AK, IY; Data curation: AK, IY; Software: AK, IY; Formal analysis: AK, IY; Investigation: AK, IY, VM, AR, MI, SM; Visualization: AK, IY; Writing – original draft preparation: AK, IY; Writing – review and editing: AK, IY, VM, AR, MI, SM; Supervision: MI, SM. All authors have read and agreed to the published version of the manuscript.

## Acknowledgments

We acknowledge the HAPIEE Study for the baseline data access and cooperation (supported by Welcome Trust and the US National Institute of Aging). The authors are grateful to Dr. L. Scherbakova for phenotypes database management.

